# A Murine Fecal Slurry Insult Model of Polymicrobial Sepsis Defines an Early Window of Outcome Divergence

**DOI:** 10.64898/2026.11.27.769769

**Authors:** Megan Ballard, Debra Saunders, Martijn A. van der Ent, Audrey C.A. Cleuren

**Affiliations:** Cardiovascular Biology Research Program, Oklahoma Medical Research Foundation, Oklahoma City, Oklahoma, USA; Department of Cell Biology, College of Medicine, University of Oklahoma Health Campus, Oklahoma City, Oklahoma, USA

**Keywords:** polymicrobial sepsis, fecal slurry, murine sepsis score, endothelial injury

## Abstract

Sepsis is a life-threatening condition caused by a dysregulated host response to infection, yet the factors that determine progression to recovery or death remain incompletely understood. This study establishes and characterizes a murine model of polymicrobial sepsis using an intraperitoneal fecal slurry insult (FSI) dosed to target 50% lethality, defined by a humane endpoint, without antibiotics or fluid resuscitation. FSI administration at 0.68 mg/g body weight resulted in a 52% survival rate (n=63) with no significant difference in survival between sexes. Serial murine sepsis scores (MSS) began to diverge between survivors and non-survivors 4-8 hours after induction, with clear separation by 10 hours post-FSI, more than 20 hours before the median time to humane endpoint was reached. At collection, non-survivors had lower body temperature and blood glucose, and higher circulating markers of systemic inflammation, endothelial injury, and kidney injury than survivors. Several biomarkers, including IL-6, endoglin, NGAL, and cystatin C, demonstrated strong discrimination between outcome groups. However, because samples were collected at humane endpoints occurring at variable times after sepsis induction, these findings may primarily reflect the terminal disease state rather than outcome-associated biological differences. However, sensitivity analyses restricted to late non-survivors collected at ≥42 hours post-FSI found that several markers remained higher in non-survivors, suggesting these differences are not solely attributable to sampling time, although this subset was small. Nevertheless, this work establishes an FSI model of polymicrobial sepsis that identifies an early window of outcome divergence based on the MSS, thereby providing a platform for investigating the mechanisms that drive recovery or progression to death.

## INTRODUCTION

Sepsis is a life-threatening condition in which a dysregulated host response to infection causes damage to the body’s own tissue and organs.^1^ It remains a major cause of morbidity and mortality worldwide, accounting for approximately 11 million deaths annually.^2, 3^ Despite advances in supportive care, effective treatment options remain limited, with current management primarily relying on antibiotics, source control, and fluid resuscitation.^4^ The complexity and heterogeneity of sepsis have made development of targeted therapies particularly challenging.^5–7^

During sepsis, an uncontrolled host response can disrupt normal vascular and immune function, contributing to endothelial injury, increased vascular permeability, coagulation disturbances, and impaired tissue perfusion.^8–10^ Although endothelial activation initially promotes pathogen containment and leukocyte trafficking, excessive or sustained activation can lead to vascular dysfunction, inadequate oxygen delivery, tissue injury, and ultimately severe organ dysfunction and death.^11, 12^ Clinical outcomes vary depending on the source of the infection and the magnitude of the host response. Circulating markers of inflammation and endothelial injury have been associated with disease severity and adverse outcomes in sepsis.^13, 14^ However, it remains unclear whether these biomarkers reflect outcome-specific biology or differences in disease stage at the time of blood collection. Consequently, it remains difficult to understand why some individuals recover while others progress to septic shock, multi-organ dysfunction, and death.

A major challenge in identifying determinants of sepsis outcome is the dynamic and heterogeneous nature of disease progression. Patients are often first evaluated after substantial disease progression has already occurred, making it difficult to determine when critical biological changes emerged or how those changes contributed to eventual survival outcomes.^15, 16^ Additionally, collecting serial samples before and throughout disease progression is rarely feasible, thus limiting our understanding of the factors that distinguish survivors from non-survivors.^17^

To address these limitations, experimental animal models provide an opportunity to investigate disease progression at defined time points and collect samples throughout the course of infection for molecular analysis. However, existing sepsis models are often limited in their ability to balance the biological complexity of sepsis with experimental reproducibility.^18–20^ The commonly used lipopolysaccharide (LPS) model produces a reproducible inflammatory response but does not represent a true infection, whereas the cecal ligation and puncture (CLP) model induces polymicrobial sepsis at the expense of increased variability arising from differences in surgical technique.^21, 22^ The fecal slurry insult (FSI) model offers an alternative approach that combines the complexity of polymicrobial infection with improved experimental standardization by administering a homogenized fecal inoculum via intraperitoneal injection.^23, 24^ Although this model has demonstrated reproducibility and predictable dose-dependent effects on disease outcome, comprehensive characterization of disease progression, vascular function, and organ damage remains limited.

Here, we characterize a murine FSI model of polymicrobial sepsis at a targeted LD50 dose in both males and females by evaluating disease progression and identifying factors associated with divergent survival outcomes. Unlike models in which antibiotics or fluid resuscitation are administered, our approach intentionally avoids therapeutic intervention to better understand the underlying biological changes occurring in sepsis progression. We evaluated the bacterial composition of the fecal slurry, assessed clinical severity, systemic inflammation, endothelial dysfunction and markers of organ damage, and examined their relationship with survival. We then performed sensitivity analyses to determine whether these associations remained after accounting for the sampling-time differences inherent to endpoint-based designs. Together, these studies provide a comprehensive characterization of the FSI model, describe candidate serum markers associated with lethal outcome, and define an early window of outcome divergence, thus establishing a foundation for investigating mechanisms of recovery and progression during polymicrobial sepsis.

## MATERIALS AND METHODS

### Animals

All animal procedures were approved by the Institutional Animal Care and Use Committee at the Oklahoma Medical Research Foundation (IACUC 25-59). Male and female mice on a C57BL/6J background were bred and housed in ventilated cages under a 12-hour light/dark cycle with controlled temperature and humidity and provided ad libitum access to food and water. Mice underwent the FSI model between 14 and 18 weeks of age.

### FSI model of polymicrobial sepsis

Two independent batches of fecal slurry were generated by collecting fresh fecal pellets from a cohort of healthy wild-type donor mice and homogenizing them in sterile saline within 15 minutes of collection at a concentration of 200 mg/mL. Insoluble material was removed by filtration through a 70 μm cell strainer, and the resulting fecal slurry was mixed 1:1 with sterile 30% glycerol, aliquoted, and stored at −80°C to preserve bacterial viability and experimental consistency.^24, 25^ To assess batch reproducibility, microbiome profiling was performed via shallow shotgun sequencing (Transnetyx), generating approximately 2 million paired-end reads per sample. Bacterial composition was analyzed at the taxonomic level and compared between batches using Bray–Curtis dissimilarity. Prior to injection, equal volumes of the two batches were pooled. To achieve approximately 50% lethality, mice received an intraperitoneal injection with 0.68 mg feces / g body weight. Mice injected i.p. with 15% glycerol in phosphate-buffered saline (PBS) served as vehicle-treated controls.

### Post-FSI monitoring and humane endpoints

Mice were monitored at approximately 2-hour intervals for 48 hours following FSI administration using an adapted murine sepsis score (MSS) ^26, 27^ to assess disease severity and determine humane endpoints. Scoring was performed by observers blinded to treatment. Serial MSS assessments consisted of 9 parameters, each scored from 0 to 4, including respiratory function (rate and quality), neurological status (response to stimulus, activity, and level of consciousness), physical appearance (coat and eye condition), body temperature, and percent body weight loss. Blood glucose was measured at the time of tissue collection and included as a tenth component of the terminal MSS. Mice that reached a score of ≥20 on two consecutive assessments were euthanized and classified as non-survivors, whereas mice surviving to 48 hours after FSI were euthanized and classified as survivors. Non-survivor status therefore reflects progression to a predefined humane endpoint indicative of severe terminal disease rather than observed death. Animals were euthanized via exsanguination under deep isoflurane anesthesia. Blood for serum analysis was collected by cardiac puncture, followed by transcardiac perfusion with 10 mL PBS and tissue collection for downstream analyses.

### Quantification of serum biomarkers

Serum concentrations of inflammatory, endothelial, and organ injury markers were measured using commercially available enzyme-linked immunosorbent assay (ELISA) kits according to the manufacturers’ instructions, with samples and standards run in duplicate. Serum levels of tumor necrosis factor alpha (TNF-α), interleukin-1 beta (IL-1β), endoglin, E-selectin, lipopolysaccharide-binding protein (LBP), cystatin C, neutrophil gelatinase-associated lipocalin (NGAL), and kidney injury molecule-1 (KIM-1) were quantified using assays from Elabscience. Soluble vascular endothelial cadherin (sVE-cadherin) was measured using an ELISA kit from Boster Biological Technology, and serum interleukin-6 (IL-6) was measured using an assay from PeproTech.

Serum samples were diluted as specified in **Supplemental Table S1**, and absorbance was measured at 450 nm using a FLUOstar Omega microplate reader (BMG Labtech). Analyte concentrations were calculated based on assay-specific standard curves.

### Histology

Kidneys were collected from each experimental group. At harvest, one kidney was fixed overnight in 4% paraformaldehyde (PFA) at 4°C, paraffin embedded, and sectioned at 5 μm. The contralateral kidney was cryoprotected in sucrose and embedded in optimal cutting temperature (OCT) compound. Histological assessment was performed using hematoxylin and eosin (H&E) staining. Periodic acid-Schiff (PAS) staining was additionally performed to assess renal tubular injury through evaluation of the brush border. Immunofluorescence (IF) staining was performed on 10 μm renal cryosections. Following fixation in 4% PFA for 10 minutes, sections were washed, permeabilized, and blocked for 1 hour at room temperature in donkey blocking buffer containing 1% bovine serum albumin (BSA), 0.5% Triton X-100, 1X PBS, and 2% donkey serum. Sections were incubated with primary antibodies targeting CD31, CD45 or KIM-1, followed by species-specific secondary antibodies (**Supplemental Table S2**). Slides were mounted with ProLong Glass Antifade Mountant with NucBlue Stain (Invitrogen). Images were acquired using a Zeiss Axioscan slide scanner at 20x magnification, and IF images were acquired using a Nikon AXR confocal microscope at 20x or 60x magnification.

### Western blot analysis

Lung tissue was homogenized in ice-cold RIPA lysis buffer supplemented with protease and phosphatase inhibitors (Sigma Aldrich) and centrifuged at 21,000 ×g for 10 minutes at 4°C to remove cellular debris. Protein concentrations were determined using a protein DC assay (BioRad). Equal amounts of protein (40 μg/lane) were separated under denaturing conditions on a 4–12% Tris-polyacrylamide gel and transferred to a PVDF membrane using the iBlot 2 System (Invitrogen). Membranes were blocked in 5% milk in Tris-buffered saline containing 0.1% Tween-20 (TBST) for 1 hour at room temperature followed by overnight incubation at 4°C with primary antibodies against CD45, NF-κB, cleaved caspase-3, and β-actin (**Supplemental Table S2**). Following TBST washes, membranes were incubated with HRP-conjugated secondary antibodies (**Supplemental Table S2**) and visualized by enhanced chemiluminescence (ECL) using the Invitrogen iBright750 system.

### Statistical Analysis

Statistical analyses were performed using GraphPad Prism (version 10). Data were assessed for normality and differences among groups were evaluated using Welch’s ANOVA with Dunnett’s T3 multiple comparisons test for parametric data, and Kruskal–Wallis test with Dunn’s multiple comparisons test for nonparametric data. Survival between sexes was compared using the Gehan-Breslow-Wilcoxon test. Receiver operating characteristic (ROC) curve analyses were performed to evaluate the ability of selected serum biomarkers to distinguish survivors from non-survivors, with discriminatory performances being assessed by the area under the curve (AUC) and corresponding 95% confidence intervals. Associations between sampling time and individual experimental parameters were assessed using Spearman’s rank correlation. Sensitivity analyses were performed by comparing survivors with non-survivors that reached humane endpoints ≥42 hours post-FSI to evaluate whether observed associations persisted after accounting for differences in sampling time. Unless otherwise specified, a *p*-value <0.05 was considered statistically significant.

## RESULTS

### Inoculum characterization and establishment of the FSI murine sepsis model

To characterize the microbial composition of the inoculum, fecal slurry glycerol stocks were analyzed by shallow shotgun sequencing. Bacteroidales (53.8%) and Eubacteriales (30.6%) were the most abundant bacterial orders (**Supplemental Figure 1)**. Two independently prepared stocks demonstrated high similarity in microbial composition, with a Bray-Curtis dissimilarity of 0.1.^28^ Because stocks were pooled prior to administration, batch-specific lethality was not assessed.

A single intraperitoneal injection of 0.68 mg feces / g body weight resulted in approximately 50% lethality. Of 63 mice, 33 survived to 48 hours (52% survival; 95% CI 40-64%), whereas 30 reached the predefined humane endpoint between 16 and 47 hours post-FSI (**Figure 1A**). Both males (n=37) and females (n=26) were included because sex has been previously shown to influence inflammatory responses and sepsis outcomes.^29–31^ Survival did not significantly differ between males (57%; 21/37 survivors) and females (46%; 12/26 survivors; *p*=0.3114; **Supplemental Figure 1**).

**Figure 1:**
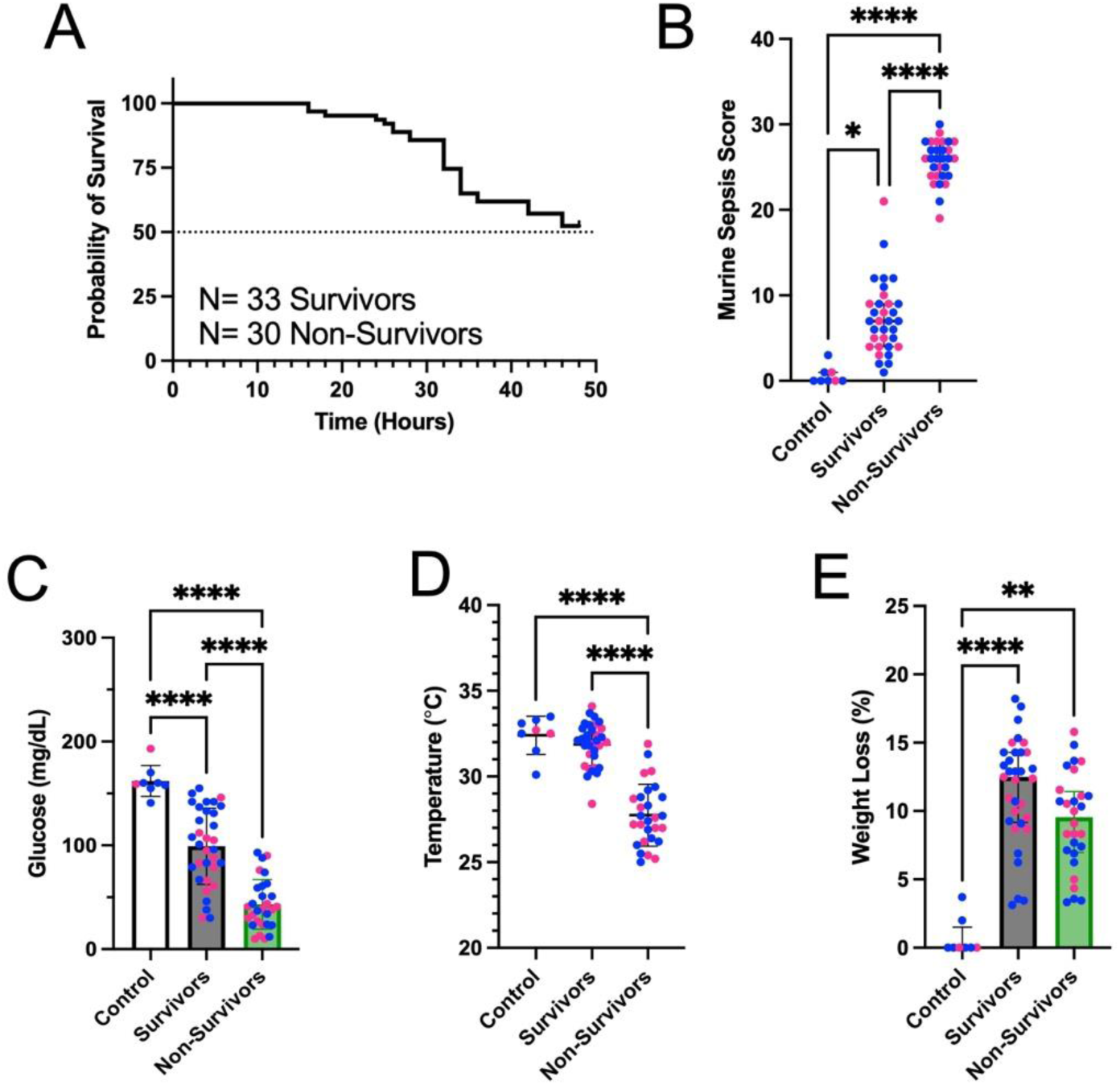
Physiological measurements distinguish survivors from non-survivors after FSI challenge. **(A)** Kaplan–Meier survival of FSI-treated mice (n = 33 survivors, n = 30 non-survivors); the dotted line indicates 50% survival. **(B)** Murine sepsis score (MSS) at the time of collection, **(C)** blood glucose, **(D)** body temperature, and **(E)** percent weight loss in vehicle-treated controls, survivors, and non-survivors. Data points represent individual mice (magenta = female, blue = male); bars and whiskers indicate either median ± IQR (panels B and E), or mean ± SD (panels C and D). Statistical significance was assessed using Welch’s ANOVA with Dunnett’s T3 multiple comparisons test for parametric data or the Kruskal–Wallis test with Dunn’s multiple-comparisons test for nonparametric data. \**p* < 0.05, \*\*\**p* < 0.001, \*\*\*\**p* < 0.0001.

### Physiological measurements differ between survivors and non-survivors

Physiological measurements differed across vehicle-treated controls, survivors and non-survivors (**Figure 1B-E**). MSS was highest in non-survivors (median 26, IQR 24–28), compared to survivors (median 7, IQR 4–9) and controls (median 0, IQR 0–1; *p* < 0.0001; **Figure 1B**). Blood glucose levels decreased progressively across groups, from 162 ± 14.87 mg/dL in controls to 99.15 ± 36.74 mg/dL in survivors and 43.21 ± 24.01 mg/dL in non-survivors (*p* < 0.0001; **Figure 1C**). Body temperature was significantly lower in non-survivors (27.7 ± 1.8°C) than in controls (32.4 ± 1.1°C) or survivors (31.9 ± 1.2°C; *p* < 0.0001; **Figure 1D**). Weight loss was greater in both FSI groups (survivors: median 12.5%, IQR 9.2–14.3; non-survivors: median 9.6%, IQR 7.0–11.4) compared to vehicle-treated controls (median 0%, IQR 0–1.5; *p* < 0.0001), with no significant difference between survivors and non-survivors (**Figure 1E**).

Because non-survivors were sampled upon reaching the humane endpoint, associations between physiological parameters and the time to endpoint were evaluated (**Supplemental Figure 2**). Among non-survivors, late endpoints were associated with lower blood glucose (ρ = −0.48, *p* = 0.0084), higher body temperature (ρ = 0.65, *p* = 0.0002), and greater weight loss (ρ = 0.53, *p* = 0.0037), indicating that these measures varied with disease duration at the time of collection.

### Early outcome divergence following FSI

To determine when survival outcomes began to diverge, serial MSS assessments were compared between survivors and non-survivors over time after FSI administration (**Figure 2**). Scores were similar at 2 hours post-FSI, but began to separate between 4 and 8 hours, with clear separation by 10 hours post-FSI. After peaking at approximately 8 hours, MSS declined in survivors, whereas scores in non-survivors remained elevated and progressively increased toward the humane endpoint.

**Figure 2:**
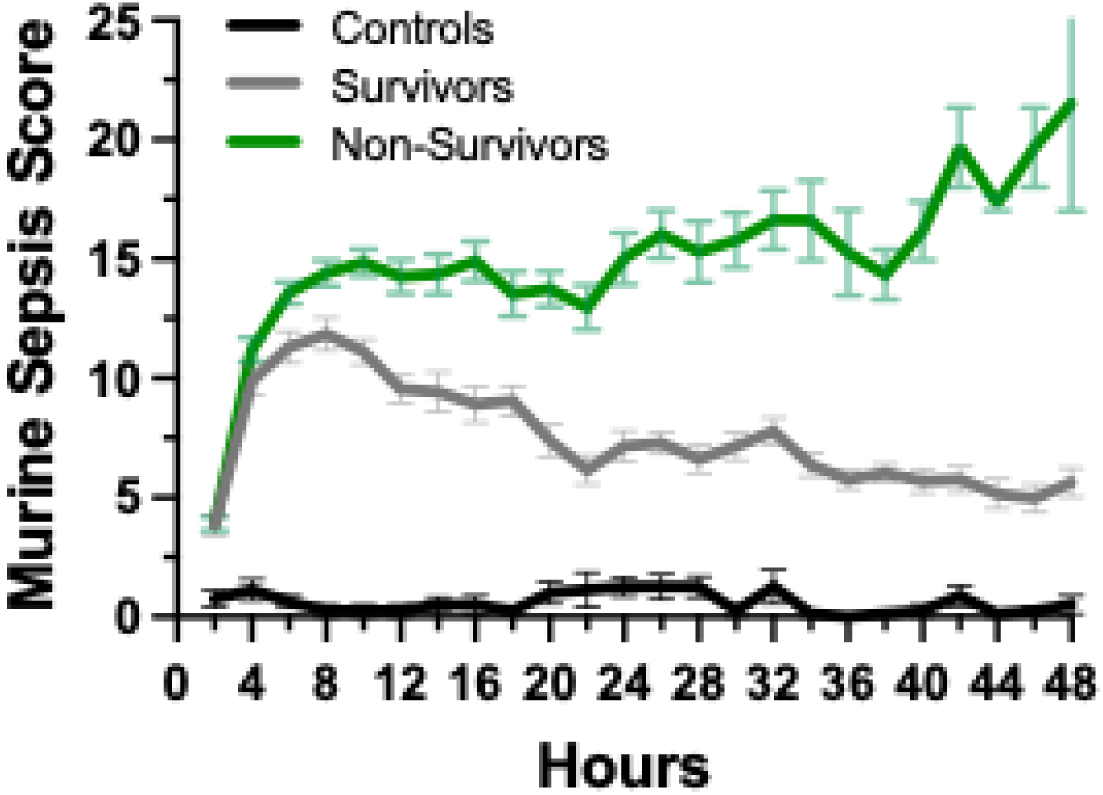
MSS trajectory diverges within hours after FSI challenge. Serial MSS were assessed approximately every 2 hours for 48 hours in survivors (n = 33) and non-survivors (n = 30). Data are presented as mean ± SEM.

At 10 hours post-FSI, the median MSS was 11 in survivors and 14.5 in non-survivors (AUC = 0.80; *p* < 0.0001). Using a threshold MSS ≥14 at 10 hours, 21 of 27 mice (78%) subsequently reached a humane endpoint, compared with 9 out of 36 mice (25%) with MSS <14. Relative to final outcome, this threshold identified 21 out of 30 non-survivors (70% sensitivity) and 27 of 33 survivors (82% specificity). Non-survivors reached the humane endpoint at a median of 32 hours post-FSI, with only 3 of 30 reaching the endpoint by 20 hours. Thus, divergence in disease severity was detectable more than 20 hours before the median time to endpoint, suggesting a pre-terminal window during which survivors and non-survivors are separable by MSS.

### Inflammatory responses distinguish survival outcomes

Serum levels of IL-6, IL-1β, and TNF-α were measured to assess systemic inflammation across survival outcomes (**Figure 3A-C**). Cytokine concentrations were markedly elevated in non-survivors compared with survivors and controls. IL-1β increased to a median of 23.58 pg/mL (IQR 3.08–52.85; *p* = 0.0002), while IL-6 and TNF-α reached median concentrations of 35.1 ng/mL (IQR 24.4–94.7; *p* < 0.0001) and 10.7 ng/mL (IQR 8.2–17.5; *p* < 0.0001), respectively. Cytokine concentrations in controls and most survivors were below the limit of detection at the assay dilutions used.

**Figure 3:**
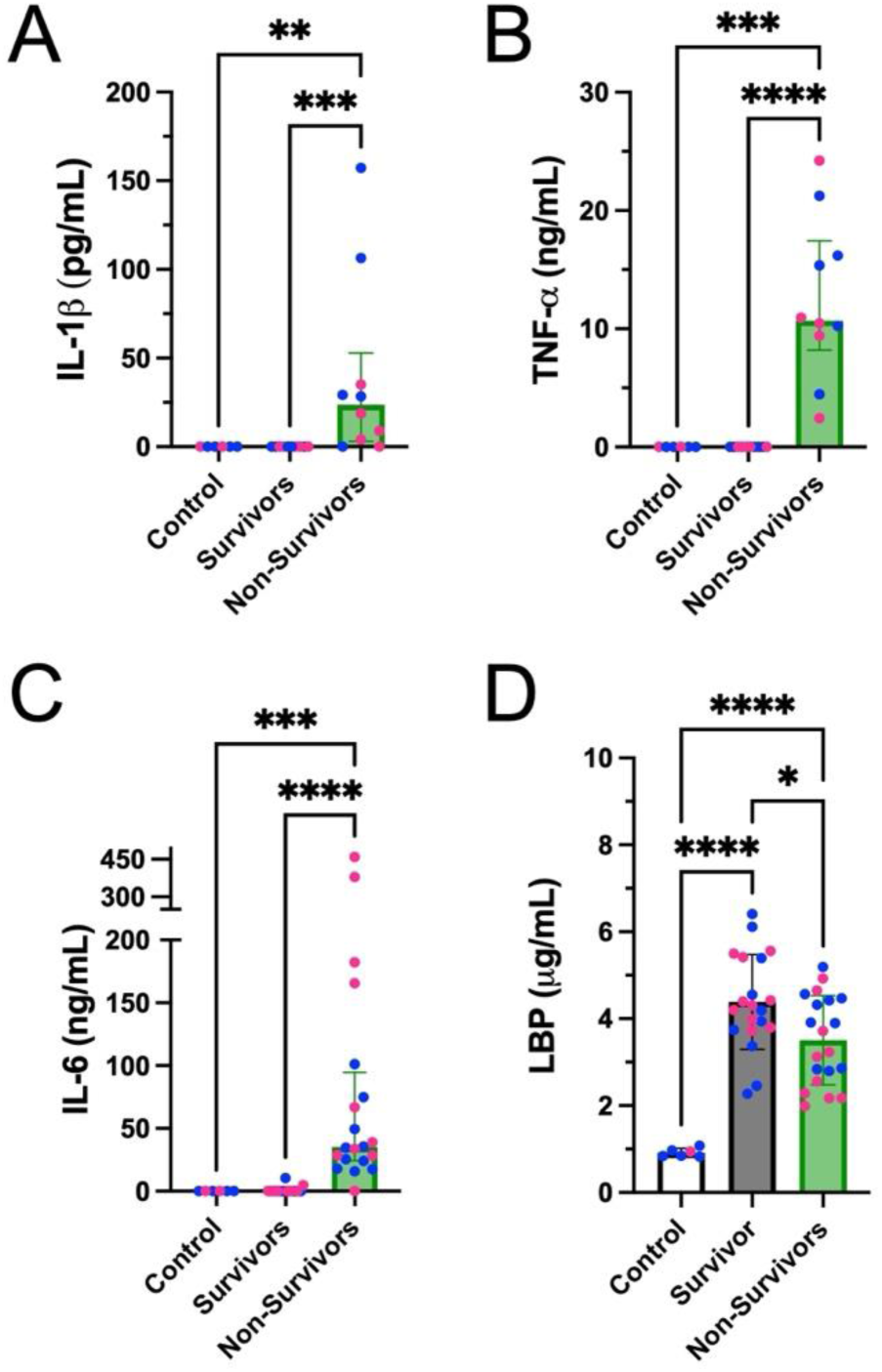
Serum inflammatory markers and LBP differ between survival outcomes. (A) IL-1β, (B) TNF-α, (C) IL-6, and (D) LBP levels measured in serum at the time of collection. Data points represent individual mice (magenta = female, blue = male); bars and whiskers indicate either median ± IQR for IL-1β, TNF-α and IL-6, or mean ± SD for LBP. Cytokine concentrations in controls and most survivors were below the lower limit of detection at the assay dilutions used as indicated in Supplemental Table S1. Statistical significance was assessed using Welch’s ANOVA with Dunnett’s T3 multiple comparisons test for parametric data or the Kruskal–Wallis test with Dunn’s multiple-comparisons test for nonparametric data. \**p* < 0.05, \*\**p* < 0.01, \*\*\**p* < 0.001, \*\*\*\**p* < 0.0001.

Lipopolysaccharide-binding protein (LBP), an acute phase protein induced by bacterial exposure, also differed significantly among groups (**Figure 3D**). LBP concentrations were lowest in controls (0.92 ± 0.10 μg/mL), increased in survivors (4.39 ± 1.09 μg/mL), and remained elevated in non-survivors (3.50 ± 1.02 μg/mL; *p* <0.0001). In contrast to the marked differences observed in circulating cytokines, immune cell infiltration in the kidney and measurements of CD45, NF-κβ, and cleaved caspase-3 in lung lysates showed no consistent differences between outcome groups (**Supplemental Figure 3**).

### Circulating factors of endothelial injury and dysfunction

To assess endothelial activation and injury, circulating levels of endoglin, soluble VE-cadherin, and soluble E-selectin were measured (**Figure 4**). Endoglin was significantly elevated in non-survivors (median 18.13 ng/mL, IQR 15.94-22.01) compared with survivors (median 10.76, IQR 10.36-12.35) and vehicle-treated control (median 11.61, IQR 10.01-11.99; *p* < 0.0001). Similarly, sVE-cadherin concentrations were increased in non-survivors (345.6 ± 76.4 ng/mL) relative to survivors (147.7± 25.5 ng/mL) and controls (14.0 ± 9.9 ng/mL; *p* < 0.0001). Soluble E-selectin followed the same pattern, with the highest levels observed in non-survivors (257.8 ± 80.5 ng/mL) compared to survivors (33.7 ± 6.9 ng/mL) and controls (48.8 ± 15.1 ng/mL; *p* < 0.0001). Endoglin and E-selectin concentrations in survivors were similar to controls, whereas sVE-cadherin remained elevated in survivors as compared to controls. Together, these findings are consistent with greater endothelial injury at the time of collection.

**Figure 4:**
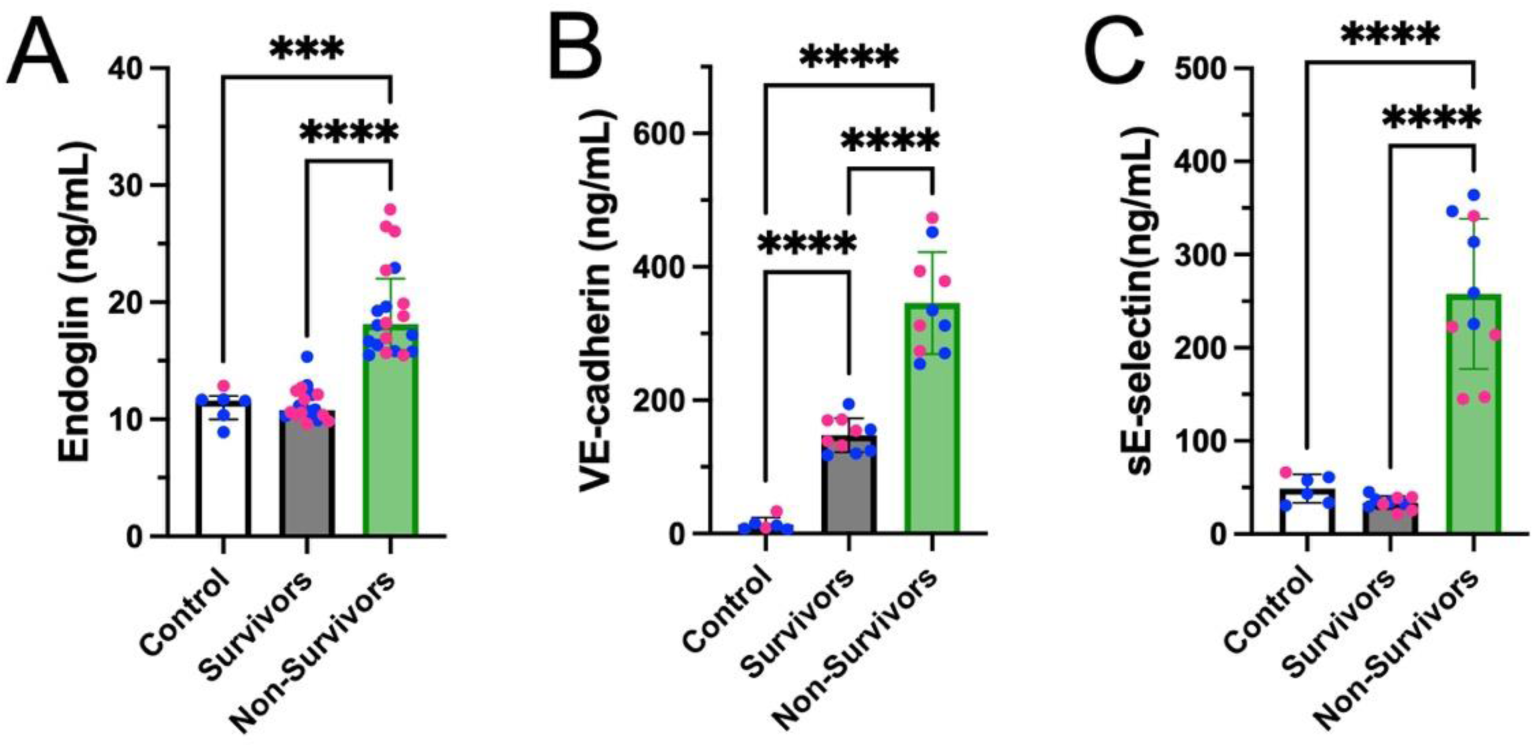
Circulating markers of endothelial injury and dysfunction. (A) Endoglin, (B) soluble VE-cadherin, and (C) soluble E-selectin levels measured in serum at the time of collection. Data points represent individual mice (magenta = female, blue = male); bars and whiskers indicate either median ± IQR for endoglin, or mean ± SD for sVE-cadherin and E-selectin. Statistical significance was assessed using Welch’s ANOVA with Dunnett’s T3 multiple comparisons test for parametric data or the Kruskal–Wallis test with Dunn’s multiple-comparisons test for nonparametric data. \*\*\**p* < 0.001, \*\*\*\**p* < 0.0001.

### Circulating markers of kidney injury

To determine whether outcome groups differed in organ injury, circulating markers of glomerular and tubular injury were measured. Cystatin C, a marker of glomerular dysfunction^32, 33^, was significantly elevated in non-survivors (median 209.0 ng/mL, IQR 167.8-271.1) compared with survivors (median 122.1 ng/mL, IQR 105.2-126.3) and controls (median 116.8 ng/mL, IQR: 111.8-135.9; *p* < 0.0001) (**Figure 5A**). Markers of tubular injury also differed among groups (**Figure 5B**), with NGAL levels being highest in non-survivors (median: 71.37 μg/mL, IQR: 63.91–106.8), followed by survivors (10.80 μg/mL, IQR: 7.20–16.23) and controls (0.46 μg/mL, IQR: 0.36–0.54; *p* < 0.0001). Similarly, serum KIM-1 concentrations differed significantly across groups with 0.025 ng/mL (IQR 0–0.374) in controls, 0.114 ng/mL (IQR 0–0.800) in survivors, and 1.033 ng/mL (IQR 0.554–3.679) in non-survivors (*p* = 0.0068). Collectively, non-survivors exhibited higher circulating markers of both glomerular and tubular injury than survivors and vehicle-treated controls.

**Figure 5:**
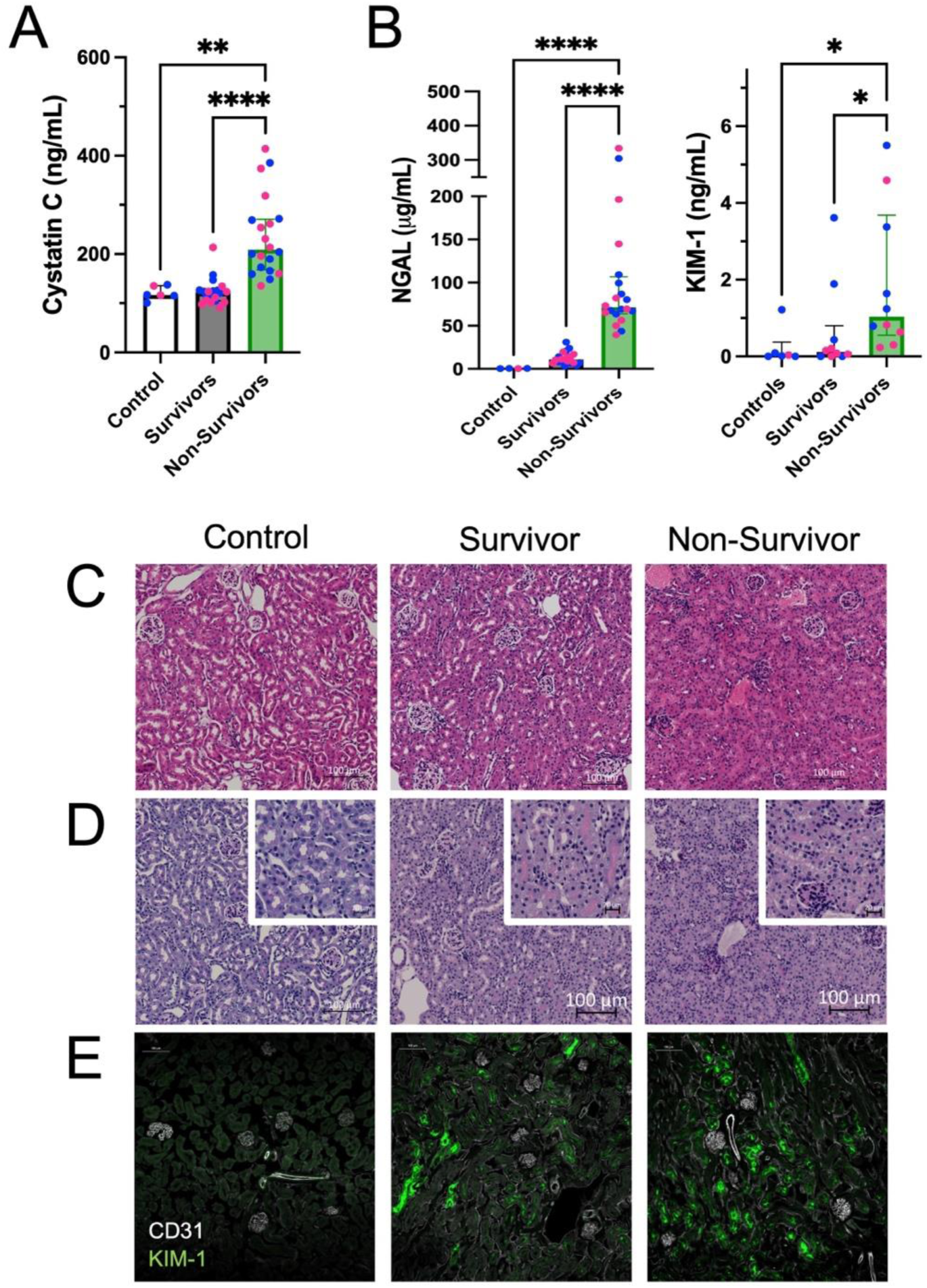
Circulating kidney injury markers and renal histology. (A) Serum cystatin C and (B) serum NGAL and KIM-1 levels measured at the time of collection. (C) Representative H&E staining and (D) PAS staining of kidney sections showing tubular dilation and loss of brush border integrity in non-survivors. (E) Representative immunofluorescence staining for CD31 (white) and KIM-1 (green) in kidney cryosections. KIM-1 staining was most prominent in non-survivors. Scale bars = 100 μm; inset scale bar = 20 μm. For panels A and B, data points represent individual mice (magenta = female, blue = male); bars and whiskers indicate median ± IQR. Statistical significance was assessed using the Kruskal–Wallis test with Dunn’s multiple-comparisons test. \**p* < 0.05, \*\**p* < 0.01, \*\*\*\**p* < 0.0001.

### Kidney histology and KIM-1 expression

To complement the circulating renal injury markers, kidney sections were evaluated histologically in a qualitative manner (**Figure 5C-E**). Representative H&E-stained sections from non-survivors demonstrated tubular dilation (**Figure 5C**), while PAS staining revealed loss of tubular brush border (**Figure 5D**). In contrast, kidneys from survivors appeared similar to controls by both stains. The severity of histopathological alterations in non-survivors varied across samples collected at different time points. These observations suggest substantial heterogeneity of renal injury among non-survivors and indicate that injury severity may vary with disease progression. Immunofluorescence staining for CD31 and KIM-1 demonstrated minimal KIM-1 expression in controls, detectable KIM-1 signal in survivors, and more prominent tubular KIM-1 expression in non-survivors (**Figure 5E**). These qualitative observations are consistent with the corresponding increase in circulating KIM-1 concentrations.

### Survival outcome and the influence of sampling time

Several physiological and biochemical measures distinguished survivors from non-survivors at the time of collection. ROC analysis identified strong discriminatory performance on multiple biomarkers, including TNF-α, endoglin, sVE-cadherin, E-selectin, NGAL, IL-6, and cystatin C (**Table 1**). Similarly, body temperature also showed a strong discriminatory ability (AUC = 0.96), whereas LBP and weight loss were poor discriminators (AUC = 0.70 and 0.68, respectively). Because survivors were collected at 48 hours post-FSI whereas non-survivors were taken down when reaching the humane endpoint (16-47 hours post-FSI), we next examined whether measures depended on sampling time among non-survivors. Nine of 13 measures were associated with time to endpoint (**Table 2**), with IL-1β, IL-6, NGAL, and cystatin C being higher in mice reaching the endpoint earlier, whereas endoglin and LBP increased with later endpoints. Since this indicates that sampling time influences several measurements, the impact of collection time was evaluated by comparing survivors to non-survivors that reach a humane endpoint ≥42 hours post-FSI. Despite the reduced sample size, IL-6, endoglin, sVE-cadherin, cystatin C, NGAL, and KIM-1 remained significantly higher in non-survivors as compared to survivors (**Table 3**).

**Table 1:** ROC analysis of physiological and circulating biomarkers for distinguishing survivors from non-survivors.

| Parameter | AUC (95% CI) | *p*-value |
|---|---|---|
| Body temperature | 0.962 (0.919 – 1.000) | <0.0001 |
| Blood glucose | 0.889 (0.809 – 0.968) | <0.0001 |
| Weight loss | 0.676 (0.541 – 0.812) | 0.018 |
| TNF-α | 1.000 (1.000 – 1.000) | 0.0002 |
| IL-1β | 0.900 (0.744 – 1.000) | 0.0025 |
| IL-6 | 0.973 (0.913 – 1.000) | <0.0001 |
| Endoglin | 1.000 (1.000 – 1.000) | <0.0001 |
| sVE-cadherin | 1.000 (1.000 – 1.000) | 0.0002 |
| E-selectin | 1.000 (1.000 – 1.000) | 0.0002 |
| LBP | 0.698 (0.532 – 0.863) | 0.033 |
| Cystatin C | 0.968 (0.915 – 1.000) | <0.0001 |
| NGAL | 1.000 (1.000 – 1.000) | <0.0001 |
| KIM-1 | 0.830 (0.632 – 1.000) | 0.0126 |

Parameters were measured at the time of collection in mice that survived to 48 hours post-FSI or mice that reached a humane endpoint (non-survivors collected between 16-47 hours post-FSI). Areas under the ROC curve (AUC) are reported with 95% confidence intervals (CI).

**Table 2:** Associations between experimental parameters and time to humane endpoint among non-survivors.

| Parameter | Correlation (ρ) | *p*-value |
|---|---|---|
| Body temperature | 0.65 | 0.0002 |
| Blood glucose | -0.48 | 0.0084 |
| Weight loss | 0.53 | 0.0037 |
| TNF-α | -0.45 | 0.19 |
| IL-1β | -0.87 | 0.0017 |
| IL-6 | -0.45 | 0.046 |
| Endoglin | 0.54 | 0.014 |
| sVE-cadherin | 0.26 | 0.47 |
| E-selectin | -0.55 | 0.098 |
| LBP | 0.67 | 0.0012 |
| Cystatin C | -0.47 | 0.039 |
| NGAL | -0.63 | 0.0030 |
| KIM-1 | 0.28 | 0.42 |

Spearman’s rank correlation coefficients (ρ) between each parameter and time to humane endpoint. Positive ρ values indicate that the higher parameter values are associated with later timepoints, whereas negative values indicate associations with earlier endpoints.

**Table 3:**
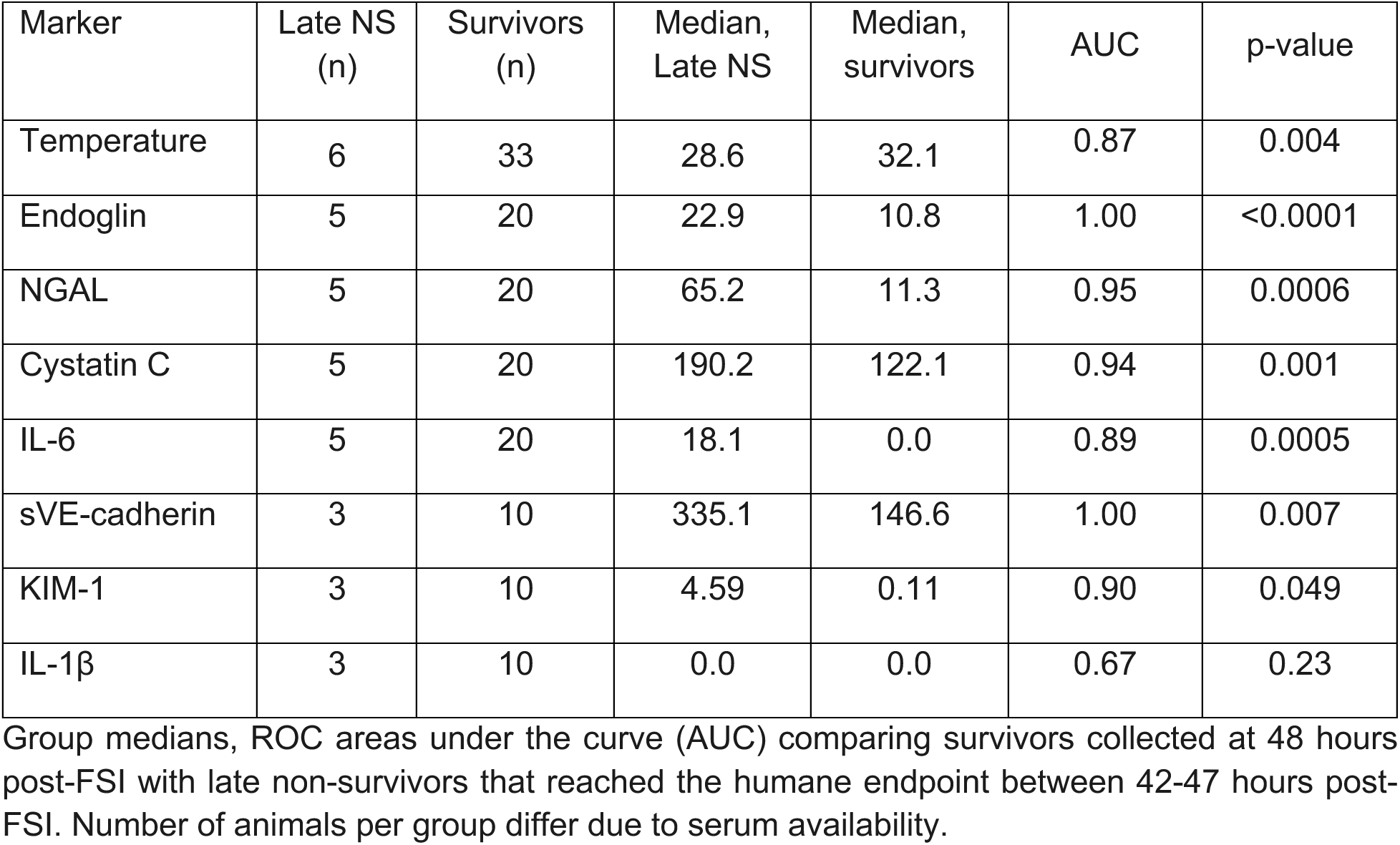
Sensitivity analysis comparing survivors with late non-survivors.

## DISCUSSION

This study characterized a murine FSI model of polymicrobial sepsis targeting 50% lethality, defined by a humane endpoint based on the murine sepsis score assessed every 2 hours. MSS values began to diverge between outcome groups within the first hours of infection, with a clear distinction present at 10 hours post-FSI, well before the median time to humane endpoint at 32 hours. Serum markers differed between outcome groups at collection, of which several remained significantly altered in late non-survivors only. Although a contribution of disease severity at the time of collection cannot be excluded, these findings suggest that differences in these markers are not solely attributable to differences in sampling time.

Using a frozen FSI glycerol stock provides a defined inoculum that is minimizes experimental variability and improves reproducibility relative to sepsis models in which the inflammatory stimulus can vary between experiments.^34, 35^ This is particularly relevant for models such as CLP, where variability in surgical technique can affect disease severity.^34^ Notably, the two independently prepared stocks showed highly similar compositions (Bray-Curtis dissimilarity 0.1), and were dominated by taxa commonly found in the human microbiome^36–38^ and associated with bacterial translocation and intra-abdominal sepsis.^39, 40^ In contrast to LPS, this complex mixture of both Gram-positive and Gram-negative bacteria thus more closely models human polymicrobial sepsis, particularly from bowel perforation or appendicitis.^41, 42^

The most notable finding was the early divergence of the MSS trajectory between survivors and non-survivors. Scores increased similarly in all FSI-treated mice during the first hours after infection, but began to diverge between 4 and 8 hours, with a clear separation present by 10 hours post-FSI. From approximately 8 hours onward, scores improved in survivors but progressively worsened in non-survivors, suggesting that differences in disease severity emerge early in the disease course, well before the median time to humane endpoint. Although this separation was not complete and the proposed 10-hour score requires prospective validation, these data identify a defined early window in which the factors driving divergent outcomes may become detectable.

Consistent with previous reports in murine sepsis, non-survivors developed marked hypothermia and hypoglycemia, reflecting physiological and metabolic alterations during severe sepsis.^43, 44^ Temperature, glucose, and weight loss were also associated with time to endpoint in non-survivors, indicating that these measures were influenced, at least in part, by differences in collection time. Circulating biomarkers further demonstrated systemic inflammation, endothelial injury, and organ dysfunction in non-survivors. Proinflammatory cytokines ( IL-6, IL-1β, and TNF-α) were highest in non-survivors, consistent with the expected active pro-inflammatory response.^45, 46^ Markers of endothelial activation and injury, including E-selectin, endoglin and sVE-cadherin, were also elevated, supporting the presence of vascular dysfunction during severe disease.^47–52^ Notably, sVE-cadherin was also elevated in survivors compared to controls, suggesting that endothelial injury occurs even in mice that ultimately recover. In addition, levels of cystatin C, NGAL and KIM-1 were higher in non-survivors, consistent with greater kidney injury^53–56^ that was supported by histological findings. Although the acute phase protein LBP remained elevated in both survivors and non-survivors, lower concentrations in non-survivors may reflect altered hepatic function during advanced disease.^57, 58^ Together, these findings identify distinct inflammatory, endothelial, and organ injury profiles associated with severe polymicrobial sepsis.

ROC analysis showed that several circulating markers distinguished survivors from non-survivors with high accuracy at collection. These differences spanned inflammatory, endothelial, and kidney injury pathways, suggesting that outcome divergence is associated with broad physiological changes rather than a single aspect of sepsis pathology. Although non-survivors were collected at humane endpoint and survivors 48 hours post-FSI, several markers remained significantly altered when the analysis was restricted to late non-survivors only (≥42 hours), indicating that the observed differences are not solely attributable to differences in sampling time. Nevertheless, confirmation in an independent cohort will be necessary, particularly given the small subset of late non-surviving animals included in this analysis.

Our findings provide several contributions to the characterization of the FSI model as, to our knowledge, it provides a more comprehensive characterization of inflammatory, endothelial, and organ injury markers than has previously been described in this model.^24, 43^ Importantly, serial blinded MSS assessment performed approximately every 2 hours for 48 hours demonstrated that clinical trajectories of survivors and non-survivors begin to diverge early after infection, providing a defined window during which outcome differences emerge. By withholding antibiotics and fluid resuscitation, this model captures the natural progression of the host response from a known time of infection and complements studies that incorporate supportive care. Finally, both male and female mice were included, thereby addressing a variable that is often underrepresented in experimental sepsis studies.^59^ Although no differences in survival or measured physiological and molecular markers were detected between sexes, future studies will be needed to fully evaluate potential sex-specific effects.

Despite these contributions, a couple limitations should be considered. Non-survivors were collected at their humane endpoint (16-47 hours post-FSI) whereas survivors were collected at 48 hours, so differences in physiological and biochemical markers may reflect both disease severity and timing of collection. Future studies incorporating time-matched survivors and bacterial burden would help define the temporal progression of these changes. In addition, the MSS threshold and 10-hour assessment window associated with outcome divergence were identified within this cohort and should be validated prospectively.

In conclusion, this study further characterizes the murine FSI model of sepsis and identifies an early divergence in disease trajectory, with MSS separating survivors and non-survivors within approximately 10 hours of infection. Assessment of systemic inflammation, endothelial, and organ injury markers revealed distinct features associated with severe disease, although terminal sampling limits interpretation of their predictive value. Overall, our findings provide the foundation for future time-matched mechanistic studies and support the utility of this model for investigating factors that contribute to differences in disease severity and survival outcome during polymicrobial sepsis.

## ACKNOWLEDGEMENTS

This work was supported by the NIH Center of Biomedical Research Excellence Program (P20GM139763). We thank the OMRF Imaging Core for their assistance with the PAS staining and slide scanning. Advice and service from Comparative Medicine is gratefully acknowledged.

---

**Supplemental Figure S1.**
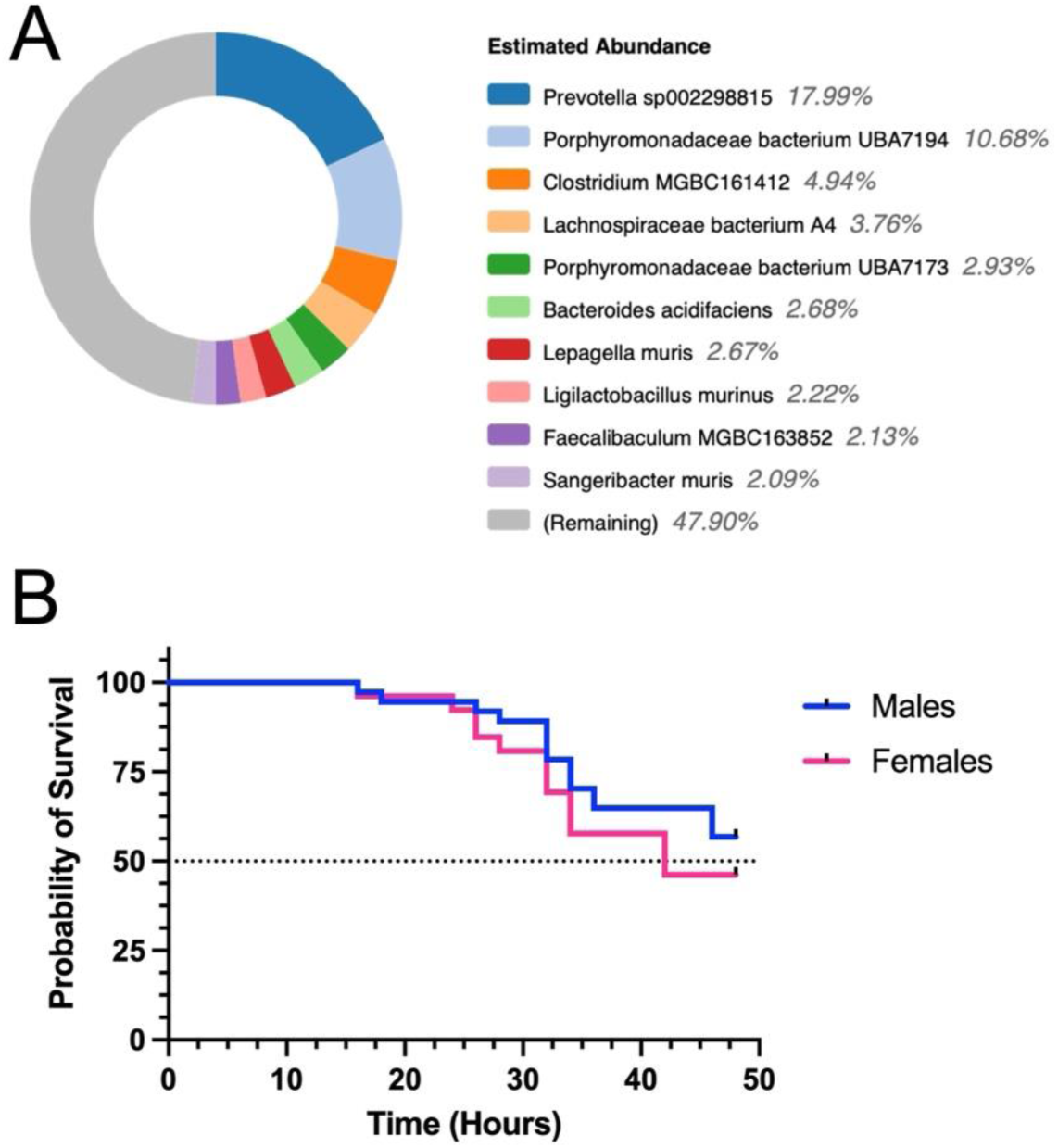
Inoculum composition and survival by sex. (A) Species-level composition of the fecal slurry inoculum determined by shallow shotgun sequencing. The 10 most abundant species are shown individually, with all remaining species grouped as "Other." (B) Kaplan-Meier survival curves for male (n = 37; 21 survivors, 57%) and female (n = 26; 12 survivors, 46%) mice following FSI challenge. The dotted line indicates 50% survival. Sex differences between survival curves were compared using the Gehan-Breslow-Wilcoxon test (*P* = 0.3114).

**Supplemental Figure S2.**
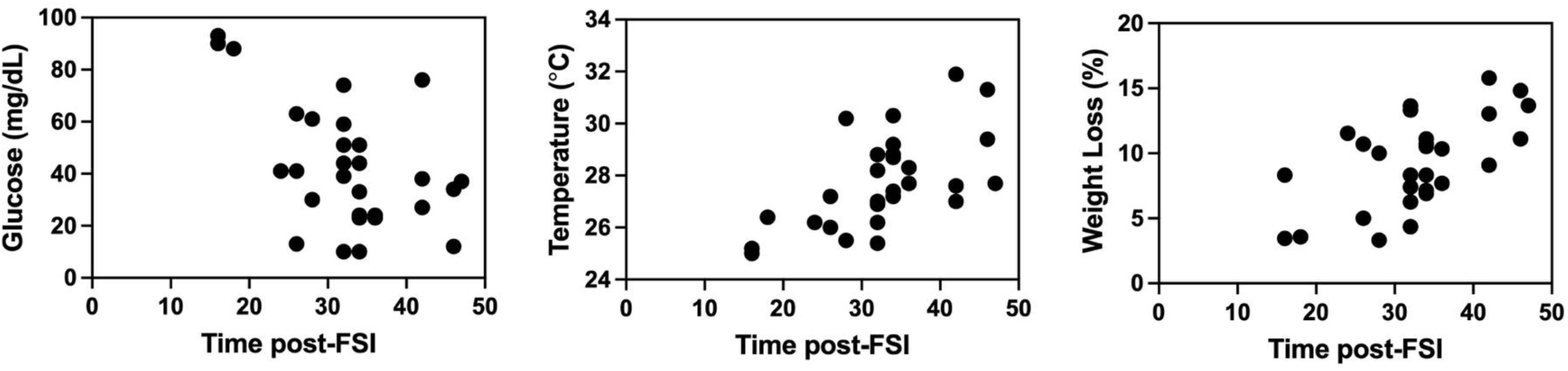
Physiological measures vary with time to humane endpoints in non-survivors. Blood glucose, body temperature, and percent weight loss at the time of collection plotted against the time to humane endpoint (hours post-FSI) for each non-survivor (n = 30). Associations were assessed using Spearman’s rank correlation: glucose ρ = −0.48 (p = 0.0084), temperature ρ = 0.65 (p = 0.0002), and weight loss ρ = 0.53 (p = 0.0037).

**Supplemental Figure S3.**
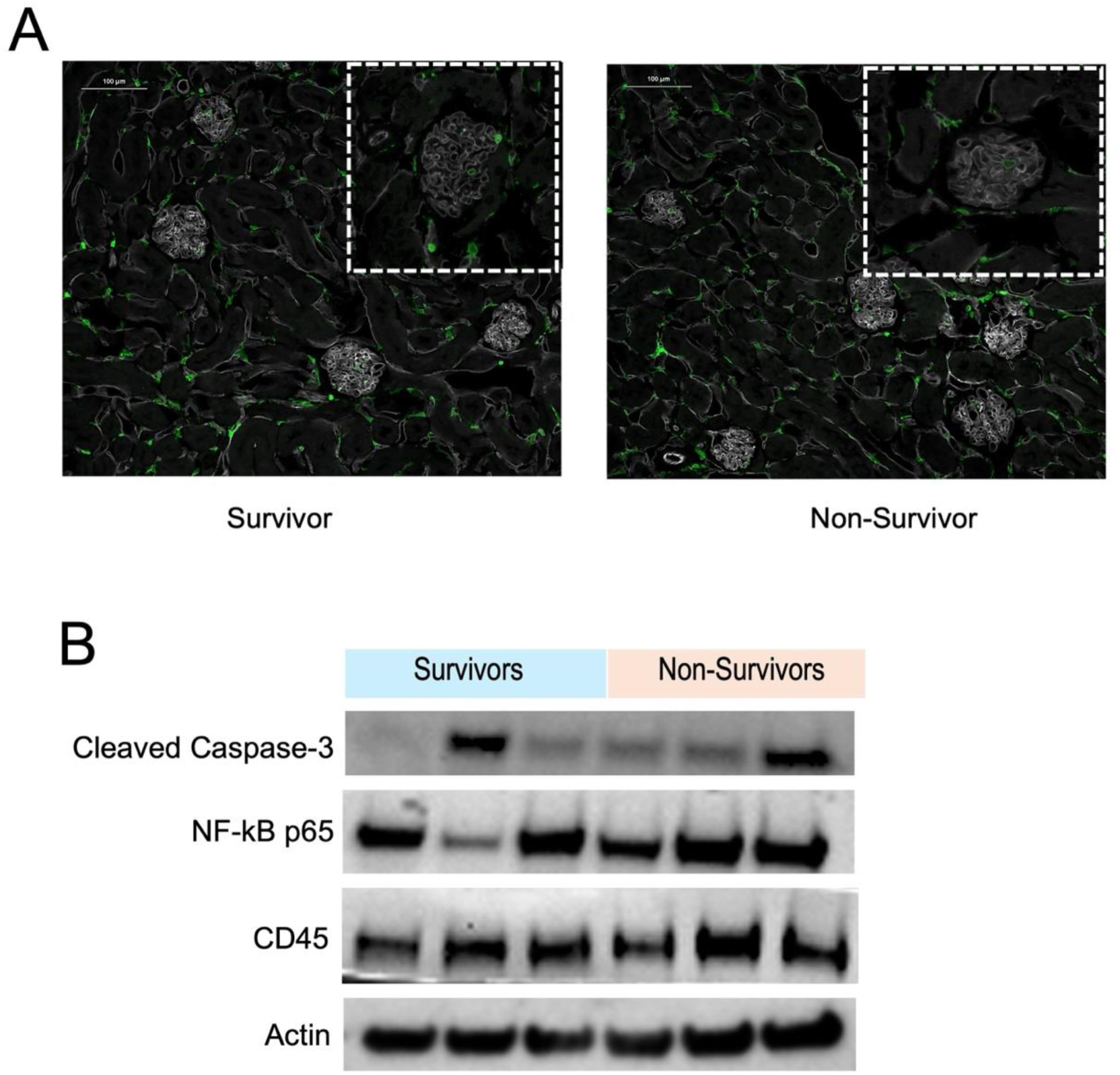
Immune-cell infiltration and inflammatory signaling are not consistently different between outcome groups. (A) Representative immunofluorescence staining of kidney cryosections from a survivor and a non-survivor showing CD31 (white) and CD45 (green). Dashed boxes indicate magnified insets. Scale bars = 100 µm. (B) Representative immunoblots of lung lysates from survivors (n = 3) and non-survivors (n = 3) probed for cleaved caspase-3, NF-κB p65, and CD45, with β-actin as a loading control.

## Notes

### Competing Interest Statement

The authors have declared no competing interest.

