## Supplemental Tables for "A Murine Fecal Slurry Insult Model of Polymicrobial Sepsis Defines an Early Window of Outcome Divergence"

### SUPPLEMENTAL INFORMATION

#### Supplementary Table S1

| Target | Supplier | Catalog # | Dilution for Serum |
| --- | --- | --- | --- |
| TNF-α | Elabscience | E-UNEL-M0103 | 1:50 |
| IL-1β | Elabscience | E-UNEL-M0064 | 1:4 |
| IL-6 | PeproTech | 900T50K | 1:250 |
| endoglin | Elabscience | E-UNEL-M0005 | 1:50 |
| VE-cadherin | Boster | EZ1318 | 1:10 for control, 1:50 for survivor,<br>1:100 for non-survivor |
| e-selectin | Elabscience | E-UNEL-M0014 | 1:10 for control and survivor,<br>1:100 for non-survivor |
| LBP | Elabscience | E-UNEL-M0097 | 1:4000 |
| cystatin-C | Elabscience | E-UNEL-M0021 | 1:1000 |
| NGAL | Elabscience | E-UNEL-M0084 | 1:1000 for control, 1:50,000 survivor,<br>1:150,000 non-survivor |
| KIM-1 | Elabscience | E-UNEL-M0072 | 1:4 |

### Supplementary Table S2

| Target | Application | Supplier | Catalog # | Host | Dilution |
| --- | --- | --- | --- | --- | --- |
| CD31 | IHC | BD Biosciences | 553370 | Rat | 1:100 |
| CD45 | IHC/WB | R and D systems | AF114 | Goat | 1:200 IHC<br>1:2000 WB |
| Cleaved Caspase-3 (Asp175) | WB | Cell Signaling Technologies | 9661T | Rabbit | 1:500 |
| NF-κβ, | WB | Cell Signaling Technologies | 8242 | Rabbit | 1:500 |
| KIM-1 | IHC | R and D systems | AF1817 | Goat | 1:100 |
| Beta-actin | WB | Cell Signaling | 4967S | Rabbit | 1:1000 |
| Peroxidase Donkey Anti-Goat | WB | Jackson Immuno Research | AB_2340390 | Donkey | 1:3000 |
| Peroxidase Goat Anti-Rabbit | WB | Sigma Aldrich | A6667-1ML | Goat | 1:3000 |
| Cy-5 conjugated AffiniPure Donkey Anti-Rat IgG (H+L) | IHC | Jackson Immuno Research | 712-175-153 | Donkey | 1:250 |
| Alexa-Fluor 488 conjucated AffiniPure Donkey Anti-Goat (H+L) | IHC | Jackson Immuno Research | 705-545-147 | Donkey | 1:250 |
